# Analysis of soluble proteins reveals discrete and continuous pathobiology across the sepsis host-response landscape

**DOI:** 10.64898/2026.12.08.772338

**Authors:** Elizabeth Chiyka, Pavol Genzor, Francis Baffour-Awuah, Joost Brandsma, Subramaniam Krishnan, William R. Hulsey, Matthew G. Bell, Ming Dong, Wei Huang, Kevin L. Schully, George Oduro, Te Vantha, Danielle V. Clark, Deborah A. Striegel, Josh G. Chenoweth

## Abstract

Precision medicine strategies that are tailored to the status of the immune system can improve sepsis outcomes. Classification of the immunological states that characterize the heterogenous sepsis syndrome will be required to repurpose therapeutics to the patients most likely to benefit from targeted interventions. Here we apply a soft clustering decomposition approach to peripheral blood proteins quantified from subjects enrolled in a combined sepsis cohort that includes both high and low- and middle-income countries. We define shared and unique pathobiological features of the identified subtypes across the host response supported by complementary leukocyte gene expression. Distinct hyper- and hypo-inflammatory sepsis subgroups are identified within a continual landscape of sepsis severity. These findings provide a foundation for biomarker-guided clinical trial design that reflects the full immunological diversity of the global sepsis burden.

## INTRODUCTION

Sepsis is a dysregulated host response to infection with organ dysfunction that continues to be a global burden despite numerous efforts to develop new interventions [1]. Nearly 20% of all deaths in 2017 were sepsis related and recent data shows that cases continue to increase [2, 3]. Heterogeneity in sepsis presentation and pathobiology are consistent with a clinical syndrome rather than one single illness suggesting that patient-centered approaches may be required to improve outcomes. Indeed, various patient stratification approaches have been embraced to facilitate the development of improved prognostic and diagnostic tools, and to enrich clinical trials for treatment responders [4]. Unsupervised analysis of sepsis multiomic data suggests host-based biological endotypes can explain disease expression in groups of sepsis patients. Several studies have converged on approximately two to four endotypes associated with variation in sepsis outcome and response to treatment. These endotypes include subgroups characterized by hyperinflammation, immunosuppression and immunocompetence [5–7]. More recently there have been efforts to generalize patient stratification approaches to populations in Low- and Middle-Income Countries (LMICs) that carry the greatest sepsis burden. Encouraging results show that transcriptomic endotypes from cohorts in Sub-Saharan Africa and Asia have conserved pathobiological programs for sepsis severity when compared to those generated in High-Income Countries (HICs) [8–11].

Although studies across HICs and LMICs have arrived at similar endotype pathobiology, direct comparative analysis of classifications by different subtype strategies shows limited concordance [10, 12]. These inconsistencies could reflect specificities in the biological signals caused by use of different tools and derivation populations to develop different models. Pathogens have also been shown to influence host-based signatures and biomarker performance [13–15]. Notably, sepsis cohorts in the global south reveal a significant contribution of tropical infections including *Leptospira*, *Orientia tsutsugamushi*, *Burkholderia pseudomallei* and Dengue virus that are not routinely observed in HICs [16–18]. It is unclear to what extent region-specific disease etiology contributes to sepsis clinical indications, treatment response and companion diagnostic thresholds [19].

The recent ImmunoSep randomized clinical trial that incorporated individual immune status demonstrated the promise of precision immunotherapy in sepsis subjects with biomarker-based inclusion criteria [20]. Similarly in another study, reanalysis of response to the TREM-1 inhibitor nangibotide revealed a statistically significant and clinically relevant decrease in mortality only in subjects with soluble TREM-1 (sTREM-1) levels above a critical threshold [21, 22]. Building upon these successes and improving sepsis outcomes globally will require further definition of quantitative biomarker features that describe sepsis heterogeneity beyond those defined in HICs [23].

We previously reported sepsis subtypes in a combined global cohort from the United States, Africa and Asia using host leukocyte gene expression data that support those reported from HICs [8]. Here we report the complementary proteomics dataset to test the hypothesis that variation in soluble blood plasma factors would reveal the immunological heterogeneity predicted by transcriptomics. Topological Data Analysis (TDA) is applied to this dataset to identify both discrete and continuous variation relevant to sepsis severity and outcome [24, 25]. Our analysis identified distinct hyper- and hypo-inflammatory sepsis subgroups within the network that traverse an orthogonal axis described by disease severity and immune dysregulation.

## RESULTS

### Peripheral blood proteins distinguish sepsis survivors from non-survivors

We quantified 29 proteins in peripheral blood plasma collected from 561 participants following enrollment into a previously described global observational study of sepsis in Ghana, Cambodia and the United States (Fig. 1a) [16]. Mortality data was available for 522 of these participants and 490 were included in a previous analysis of host-gene expression using total RNA from peripheral blood (Fig. 1b and S1a) [8]. The protein features measured reflect key inflammatory, immunomodulatory and pathogen-driven pathways that are related to sepsis pathophysiology (Fig. S1b) [26]. The final dataset showed no evidence of age or sex-driven variation (Fig. S1c,d). Comparison of individual analytes identified 16 proteins significantly different based on the 28-day mortality outcome (Fig. 1c). Those identified as significantly increased in non-survivors include the prognostic biomarkers TSG-14 (Pentraxin-3) and sTREM-1 [27, 28], pro-inflammatory cytokines such as IL-6, IL-18 and the respective innate immune and endothelial mediators LCN-2\NGAL and ANG2. The only analyte significantly lower in non-survivors was TRAIL (Fig. 1c). Sepsis clinical scoring tools have shown variable and sub-optimal performance in populations in LMICs that are often not included in derivation cohorts [16]. Diagnostics and prognostics using host-based proteomic and transcriptomic biomarkers from LMICs offer alternative solutions [10, 13]. To identify the most optimal prognostic protein biomarkers related to sepsis 28-day mortality we used feature selection followed by logistic regression and random forest modeling in our diverse global cohort. The modeling was performed with and without D-DIMER considering that levels of this analyte were observed at the upper limits of quantification by the immunoassay (Fig. 1d and Fig. S1e). Logistic regression using nine proteomic features performed best (AUROC = 0.801) and is comparable to an eight-transcript host-gene expression model previously reported for this cohort (AUROC = 0.810), and better than the qSOFA clinical tool (AUROC = 0.72) [1, 8].

**Figure 1:**
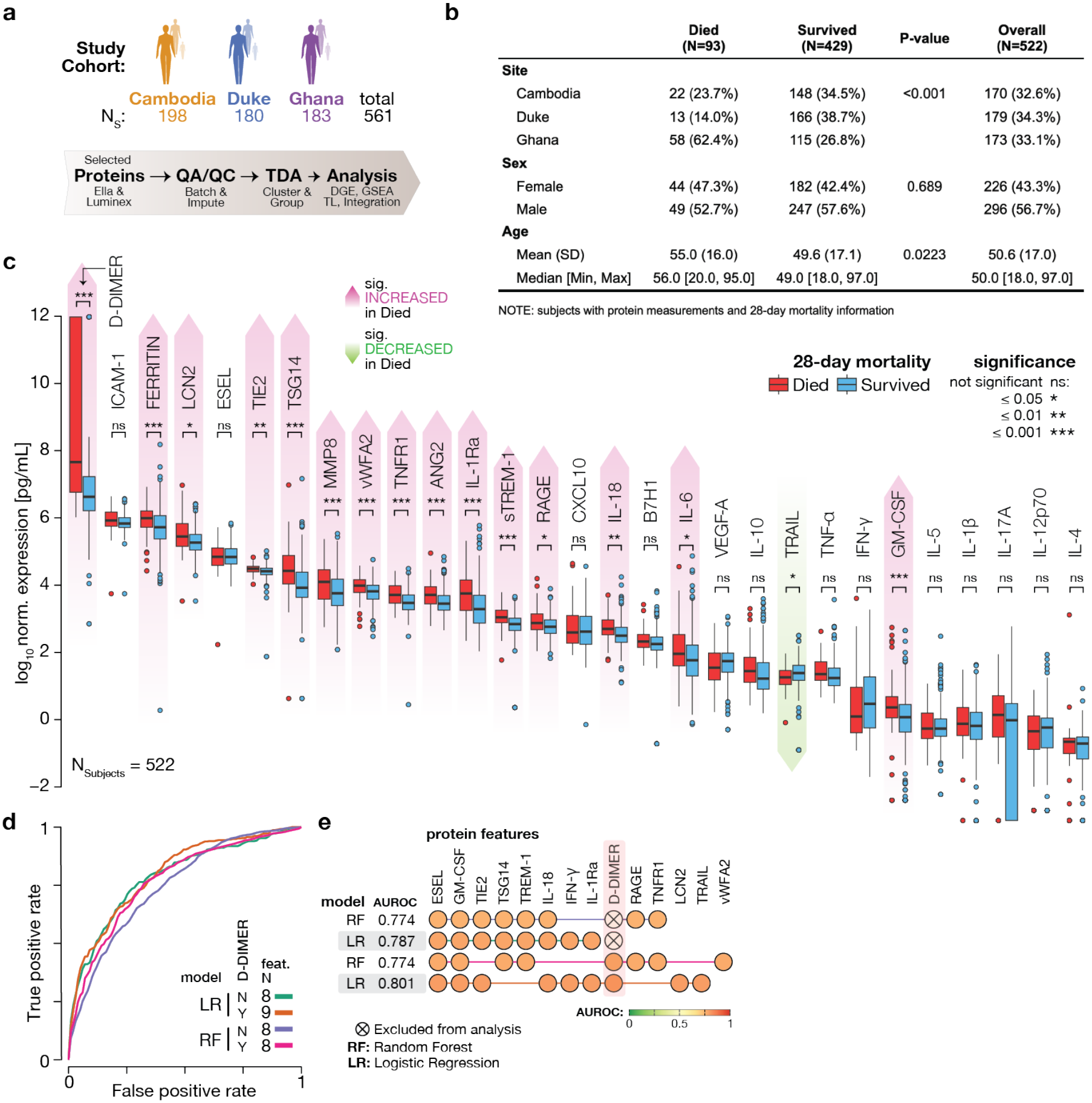
Peripheral blood proteins vary based on sepsis outcome. (a) The combined study cohort includes subjects enrolled in Cambodia (orange), Duke (blue, USA), and Ghana (purple). The protein measurements generated using the Ella or Luminex platform were used for analyses. (b) Table comparing site, sex, and age of subjects with known 28-day mortality. (c) Boxplot comparing normalized protein expression levels between subjects that died and those that survived by 28 days. The thick horizontal line corresponds to the median, the box describes interquartile range, whiskers show min and max values, and individual points correspond to outliers. Statistically significant difference is annotated above boxplots (adjusted p-value * ≤ 0.05, ** ≤ 0.01, *** ≤ 0.001, ns = not significant). Purple arrows signify analyte increase and green arrow a decrease in subjects that die within 28 days. (d) Area under receiver operating characteristic (AUROC) curves showing results of feature selection using logistic regression (LR) and random forest (RF) classifiers with and without D-DIMER. Shown are curves for the best performing sets of analytes. (e) The table showing the combination of best performing analytes as seen in (d) and their AUROC values.

### Stratification identifies subgroup-specific protein profiles

We noted that classifier performance did not increase beyond nine features (Fig. S1e) and some analytes linked to poor sepsis outcomes including TNF-α [29] were not significantly different based on 28-day mortality (Fig. 1c). To test the hypothesis that heterogeneity could inhibit the detection of differences in protein abundance and impact prognostic classifier performance, we used Topological Data Analysis (TDA) to group subjects based on shared analyte profiles [24]. The resulting TDA network has five node-groups of subjects and is defined by a major 28-day mortality gradient ranging from group tA with a low 5% mortality rate to group tE with the highest rate at 34% (Fig. 2a,b and Fig. S2a). Clinical, laboratory and hematology data from these subjects are consistent with the observed mortality gradient in the proteomic TDA network (Fig. 2d,e,f). The high mortality group tE has elevated markers and scores of multi-organ dysfunction including BUN, lactate and qSOFA versus the lower mortality groups (Fig. 2e). Group tE also captures the sepsis subjects with the greatest white blood cell counts and the least percentage of lymphocytes (Fig. 2f). To determine the most significant proteins that drive the TDA network subgroups we identified the features that best differentiate each group using a random forest classifier (Fig. S2d and Supplementary Data). MMP8 and IFN-γ are two of the important analytes that position subjects into the respective low-mortality and high-mortality groups tA and tE at opposite ends of the primary TDA network axis (Fig. S2d, Supplementary Data). Position within groups tB and tD (mortality rates of 14% and 15%) that define an orthogonal axis to the major mortality gradient can be classified using IFN-γ and IL-1Ra (Fig. S2d, Fig. S3).

**Figure 2:**
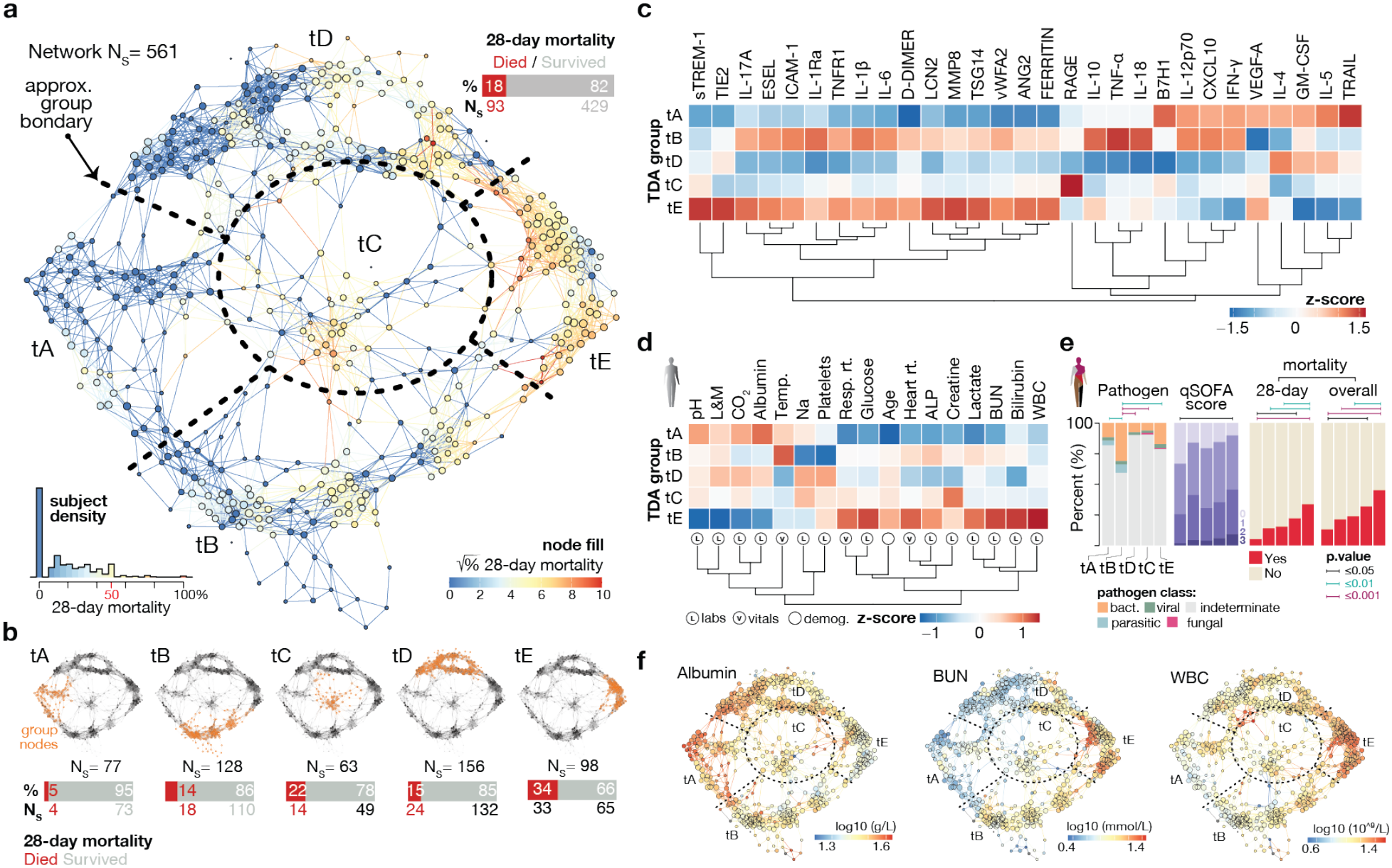
TDA identifies patient subgroups with distinct protein profiles. (a) TDA network generated using 561 sepsis subjects colored by 28-day mortality. The black dashed line depicts approximate boundaries identifying five distinct patient sub-groups. The known 28-day mortality of the cohort was 18% (top right inset). The color of each node corresponds to the mean 28-day mortality normalized using square root transformation (bottom right inset). The density of subjects in nodes with different mortality thresholds is shown (bottom left inset). (b) Subject counts and mortality information for each of the identified TDA groups from (a). Only subjects with known 28-day mortality (N_S_=522) were included in the analysis. (c) Heatmap showing comparison of protein abundance differences between TDA groups. The protein abundance was normalized using z-score for each analyte across the TDA groups and the plotted heatmap was then organized using unsupervised clustering. (d) Heatmap showing comparison of continuous laboratory measurements, vitals, and demographics between TDA groups. The values were normalized using z-score and the final heatmap organized using unsupervised clustering. (e) Plots showing comparison of categorical clinical parameters between TDA groups. The statistical significance between groups is depicted by lines above the plots with color corresponding to signal where adjusted p-value ≤ 0.05 = black, ≤ 0.01 = cyan, ≤ 0.001 = purple, no significance = no line. (f) TDA networks colored by representative clinical parameters depicting difference across groups for albumin, blood urea nitrogen (BUN) and white blood cells (WBC).

Further inspection of the individual protein analytes shows that group tE is characterized by elevated MMP8, LCN2 and sTREM-1 and reduced IFN-γ and CXCL10 versus the low mortality group tA (Fig. 2c). CXCL10 and IFN-γ protein levels in tE are similar to samples from 12-month survivors that were analyzed as a comparator (Fig. S2c, Fig. S3 and Supplementary Data). Group tB has the highest levels of IL-10, IL-18 and TNF-α while group tC is distinguished by the analyte RAGE (Fig. 2c). Group tD is notable for reduced levels of IL-1Ra, IL-10, IL-18 and TNF-α versus all other groups displaying protein levels similar to 12-month survivors despite a mortality rate of 15%. We next assessed proteomic differences between sepsis survivors and non-survivors within the TDA subgroups (Supplementary Data). This analysis revealed significant analyte differences that were not identified without the stratified approach for a subset of proteins including TNF-α, ICAM-1, B7H1 (PD-L1) and IL-17a (Fig. S3, Fig. S4 and Supplementary Data). These four analytes were all identified as being significantly different based on outcome in the TDA subgroup tB.

We repeated the feature selection and modeling based on subgroup membership to assess 28-day mortality classification. Performance increased for groups tB (AUROC = 0.923) and tE (AUROC = 0.825) versus the best model achieved when using all subjects in the cohort (Fig. 3a, Fig. 1d - AUROC = 0.801). While performance in groups tD and tC was reduced (AUROC = 0.795, and 0.770 respectively), this nearly comparable performance was achieved with only five and three analytes as opposed to nine (Fig. 3a). The low mortality group tA did not include enough non-survivors for feature selection and modeling. Taken together, the subgroups identified here by TDA are consistent with the reported endotypes for sepsis and critical illness including hyperinflammatory (tB), hypoinflammatory (tD) and immunosuppressed (tE) [8, 30, 31].

**Figure 3:**
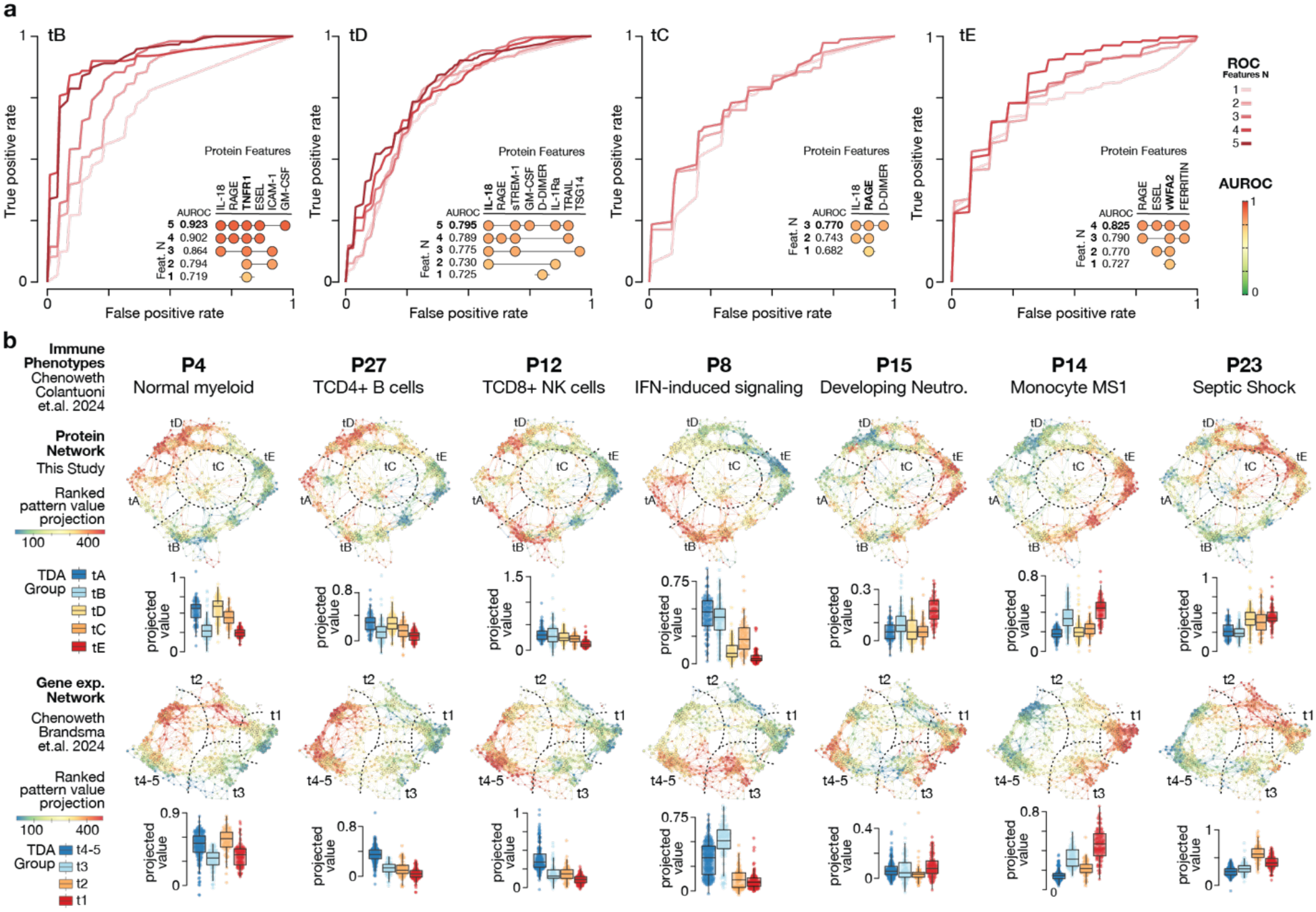
Biologically similar groups identified by protein TDA stratification. (a) The area under receiver operating characteristic (AUROC) curves for each protein TDA subgroup with sufficient 28-day mortality signal. Curves for top performing features are shown. Inset tables show the feature names and actual AUROC values as they increase in the feature selection process. (b) The immune phenotype patterns identified in the Chenoweth and Colantuoni et. al., 2024 study that described time-dependent changes in sepsis patient gene signatures were projected into the proteomic and transcriptomic TDA networks (Chenoweth and Brandsma et.al., 2024). Networks are colored by the ranked pattern projection values of immune phenotype patterns. Boxplots show the distribution of all the values in each TDA group. The thick horizontal line corresponds to median; the box describes interquartile range; whiskers show min and max values. All values are plotted as points for clarity.

### Protein-based stratification identifies biologically coherent subgroups

Previous stratification of this combined global cohort using peripheral blood gene expression data identified four TDA subgroups designated immunosuppressed (t1), immunometabolic (t2), acute-inflammation (t3), and immunocompetent (t4-5) based on variation in clinical features, host transcriptomic signatures and mortality rates [8]. Gene set enrichment analysis (GSEA) based on proteomic subgroup membership shows that interferon signaling and T-cell function are reduced in high mortality group tE (Fig. S5b) consistent with the observed decreased CXCL10 and IFN-γ protein levels (Fig. S3 and Supplementary Data). Individual genes that are most expressed in high mortality group tE include transcripts that have been implicated in dysregulated granulopoiesis such as *IL1R2*, *S100A8*, *CD177* and *DEFA3* (Fig. S5d) [32]. The TNF-α, Inflammatory Response and IL-6 GSEA pathway terms are most significantly enriched in subgroup tB matching the inflammatory proteomic profile (Figs. 2c and S5b). The hyperinflammatory gene signatures are further enriched in the tB non-survivors (Fig. S5c). Groups tC and tD are distinguished by the GSEA heme metabolism term that also characterizes the reported immunometabolic subgroup t2 (Fig. S5b) [8].

Patterns of gene expression that describe cellular immunophenotypes that we previously identified following application of the CoGAPS non-negative matrix factorization algorithm to longitudinal host blood transcriptomics were assessed to gain further insight into the subgroups [9]. The CoGAPS gene expression patterns describe cell populations including developing neutrophils (P15), Natural Killer\CD8+ T-Cells (P12) and CD4+ (P27) T-cells [9, 33]. We first determined the CoGAPS patterns that best differentiate each TDA group in both data modalities using transfer learning methods [34, 35]. We noted that the cell type designated “monocyte state 1” (MS1) defined by CoGAPS pattern 14 (P14) is the single most important feature that classifies subgroup t1 previously annotated as “immunosuppressed” in the reported transcriptomic TDA subgroups [8, 36] (Supplementary Data and Fig. 3b). MS1 cells are induced by IL-6 and have immunosuppressive properties as determined by inhibition of T-Cell proliferation and endothelial cell cytokine production [37]. In contrast, the absence of the MS1 pattern was the most significant feature that determines “immunocompetent” t4-5 membership (Fig. 3b and Supplementary Data). Application of a random forest classifier to the proteomics TDA shows that the gene expression pattern 8 (P8) is significantly used for classification into all subgroups except tC which is not effectively classified by any combination of patterns (Supplementary Data). Pattern 8 notably did not have a previously reported cellular basis but is instead highly correlated to circulating levels of IP-10\CXCL10 as shown in Chenoweth et al. and Supplementary Data [9]. This is consistent with the observation that levels of IFN-γ, a key regulator of IP-10\CXCL10, was the significant driver of variation across the proteomic TDA network. Despite the major significance of the IP-10\CXCL10 related pattern 8 to proteomic TDA subgroup classification, further inspection of the individual CoGAPS patterns shows that the MS1 pattern 14 does vary across the network (Fig. 3b). Notably MS1 cell-related pattern 14 is abundant in both tB and tE subgroups that are characterized by hyperinflammatory and immunosuppressed features respectively. This is consistent with recent reports that show a high frequency of MS1 cells in both immunosuppressive and hyperinflammatory sepsis subtypes [38].

### Convergence of Protein and Transcript-based subgroup membership

We next used SepstratifieR to assess immune dysfunction in both the proteomic and the previously reported transcriptomic subgroups [39]. SepstratifieR assigns probability to sepsis endotypes SRS1, an immunocompromised profile showing increased risk of death, SRS2, an immunocompetent profile, or SRS3, normal healthy donors [40]. We found that subjects in the respective high-mortality proteomic and gene expression subgroups tE and t1 were assigned the highest probabilities to SRS1 (0.616 and 0.683) (Figs. 4a and b). In contrast the low-mortality groups tA and t4-5 had the least probability for SRS1 classification (0.200 and 0.118). The increased probability of membership to SRS2 distinguishes tD and t2 in the TDA networks derived from both data modalities (Fig. 4a and b).

**Figure 4:**
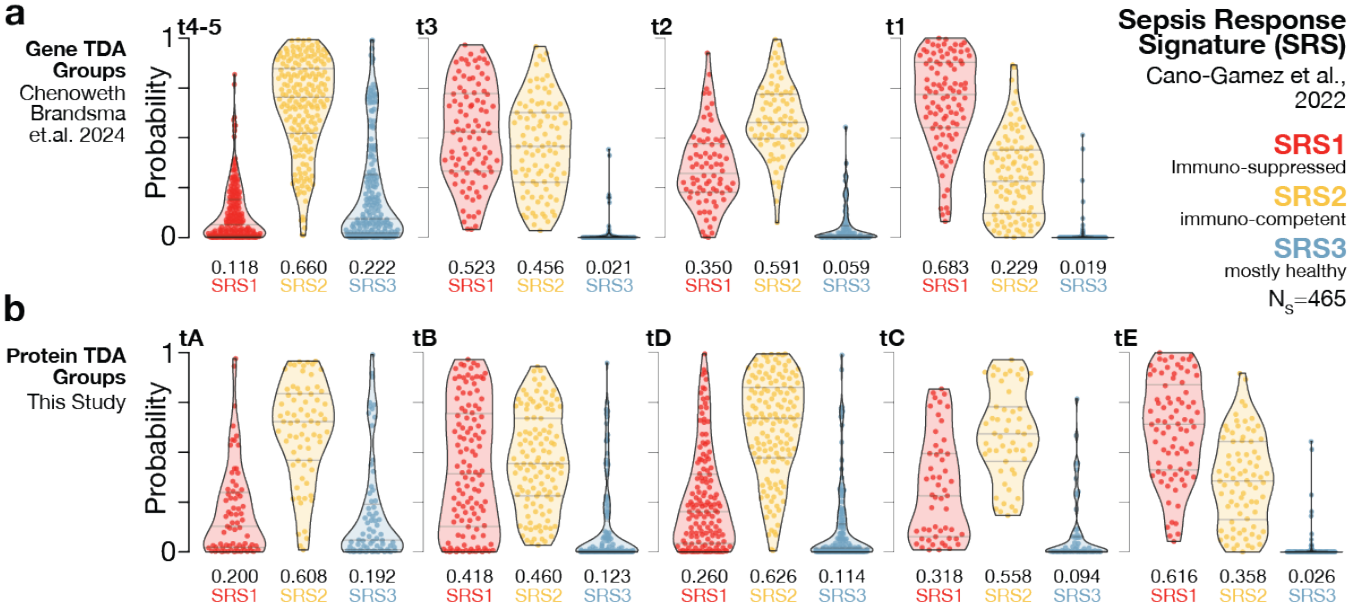
Proteomic and Transcriptomic networks converge with SRS signatures. (a) Violin plots showing the distribution of patient probabilities of being assigned to different sepsis response signature (SRS) groups for patients in gene TDA groups from Chenoweth and Brandsma et.al., study (2024). The SRS assignments were calculated using SepstratifieR classification tool. The mean probability is shown below the plots. (b) Same as in a) but for the proteomic TDA network described in this study.

The SRS classification of the subgroups and the observations from gene set enrichment and CoGAPS patterns assignment suggests that the host blood transcriptomic and plasma proteomic approaches stratify subjects based on shared biological pathways. To address this we directly compared gene expression and proteomic TDA subgroup membership to investigate convergence of the two data modalities (Fig. 5). Those subjects assigned to the high-mortality transcriptomic immunosuppressed subgroup t1 from host RNA sequencing are most often (50%) included in tE. In contrast we found that only 2% of the subjects from the low mortality immunocompetent gene expression-based subgroup t4-5 are shared with tE. Further group membership comparison by data modality shows that the highest percentage of subjects in the previously reported acute-inflammation gene expression subgroup t3 (41%) are shared with proteomics subgroup tB that has the highest levels of IL-18 and TNF-α. The majority of subjects (59%) in the RNA-based t2 are also in the protein TDA group tD (Fig. 5).

**Figure 5:**
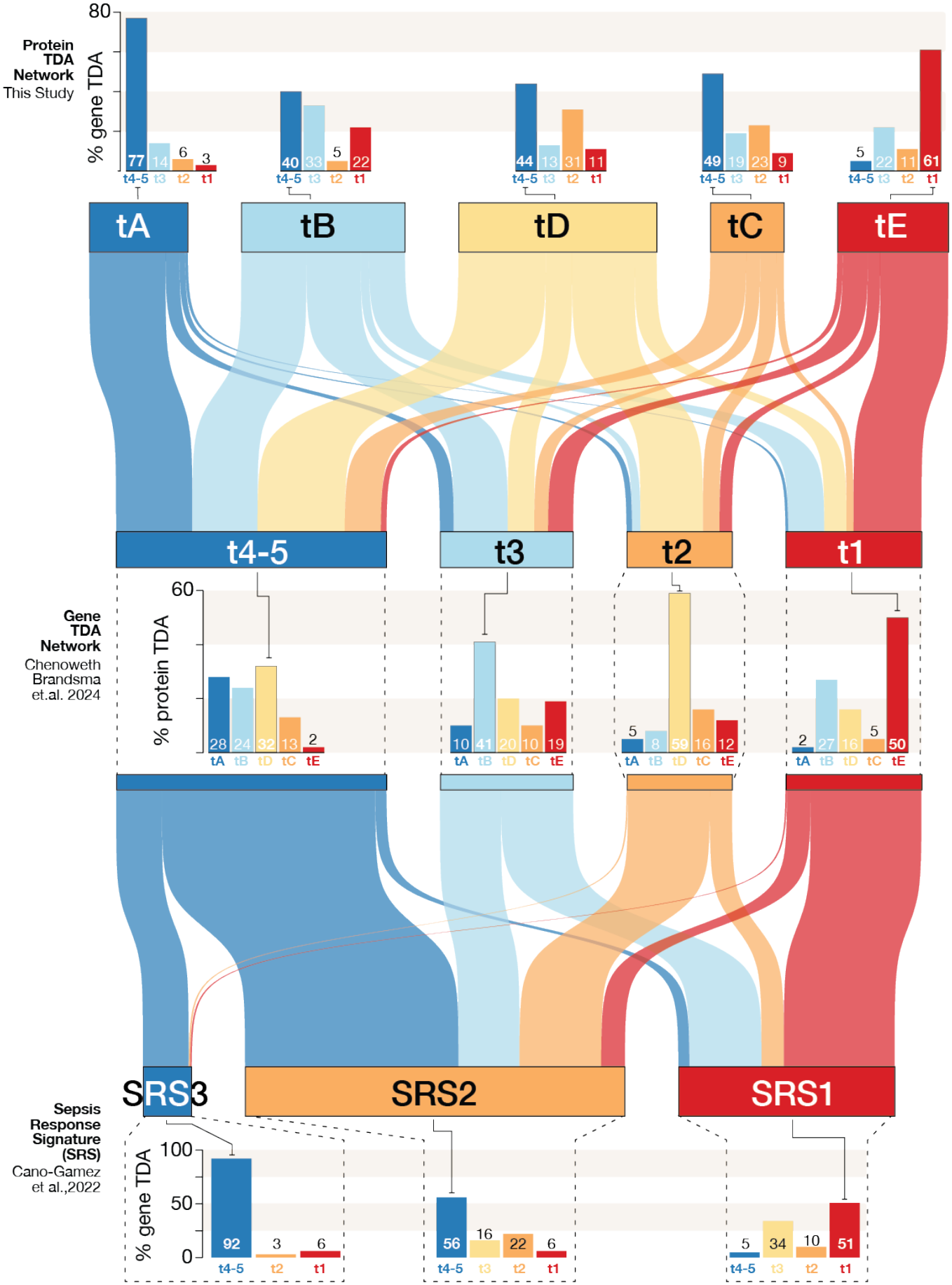
Patient-stratification approaches reproduce the mortality axis. Sankey flow diagram depicting the shared membership of patients in the proteomic TDA, transcriptomic TDA, and SRS groups. The relative percentage of subjects from each group in the following group is depicted in the barplot with percentage shown near or within the plot. The red color indicates the groups with highest mortality while the blue color refers to groups with lowest mortality.

## DISCUSSION

Across a combined cohort from Cambodia, Ghana, and the United States, five proteomic subgroups were identified along a major axis of 28-day mortality and an orthogonal axis of hyper- and hypo-inflammatory immunophenotypes (Fig. 6a). Group tA, with the lowest 28-day mortality (5%), is characterized by higher levels of IFN-γ and CXCL10 consistent with preserved adaptive immune signaling and an immunocompetent state. At the opposite extreme, group tE carries the highest mortality (34%) and is defined by elevated MMP8, LCN2, and sTREM-1 alongside markedly reduced IFN-γ and CXCL10. This biomarker profile is consistent with emergency granulopoiesis, neutrophil-driven immunosuppression, and impaired T-cell effector function. Between these poles, group tB is distinguished by the highest circulating levels of IL-10, IL-18, and TNF-α, consistent with a hyperinflammatory state, while group tD presents an opposing low-inflammatory profile with reduced IL-1Ra, IL-10, IL-18, and TNF-α levels approaching those of 12-month survivors (Fig. 6a). The targeted panel of 29 protein analytes in this study included those that would be predicted to align biologically with the previously reported transcriptomic network where dominant drivers of variation defined by gene set enrichment analysis include interferon response and TNF-α and IL-6 signaling [8]. Direct comparison of individual subject TDA membership between these proteomics subgroups and the transcriptomic-based groups supports a convergence between the data modalities with respect to sepsis pathobiology and mortality despite a less than complete overlap. The select set of proteins measured here would not be expected to describe the full spectrum of leukocyte variation captured by whole genome RNA sequencing of peripheral blood. Similarly, this proteomics-based approach using blood plasma could identify systemic or organ-specific pathology in sepsis and critical illness that might not be captured by sequencing of host leukocyte RNA alone [41]. Taken together, the coherence between the analyte profiles, clinical severity markers, and external SRS endotype assignments provides convergent validity for the proteomic TDA network structure and supports its biological interpretation.

**Figure 6:**
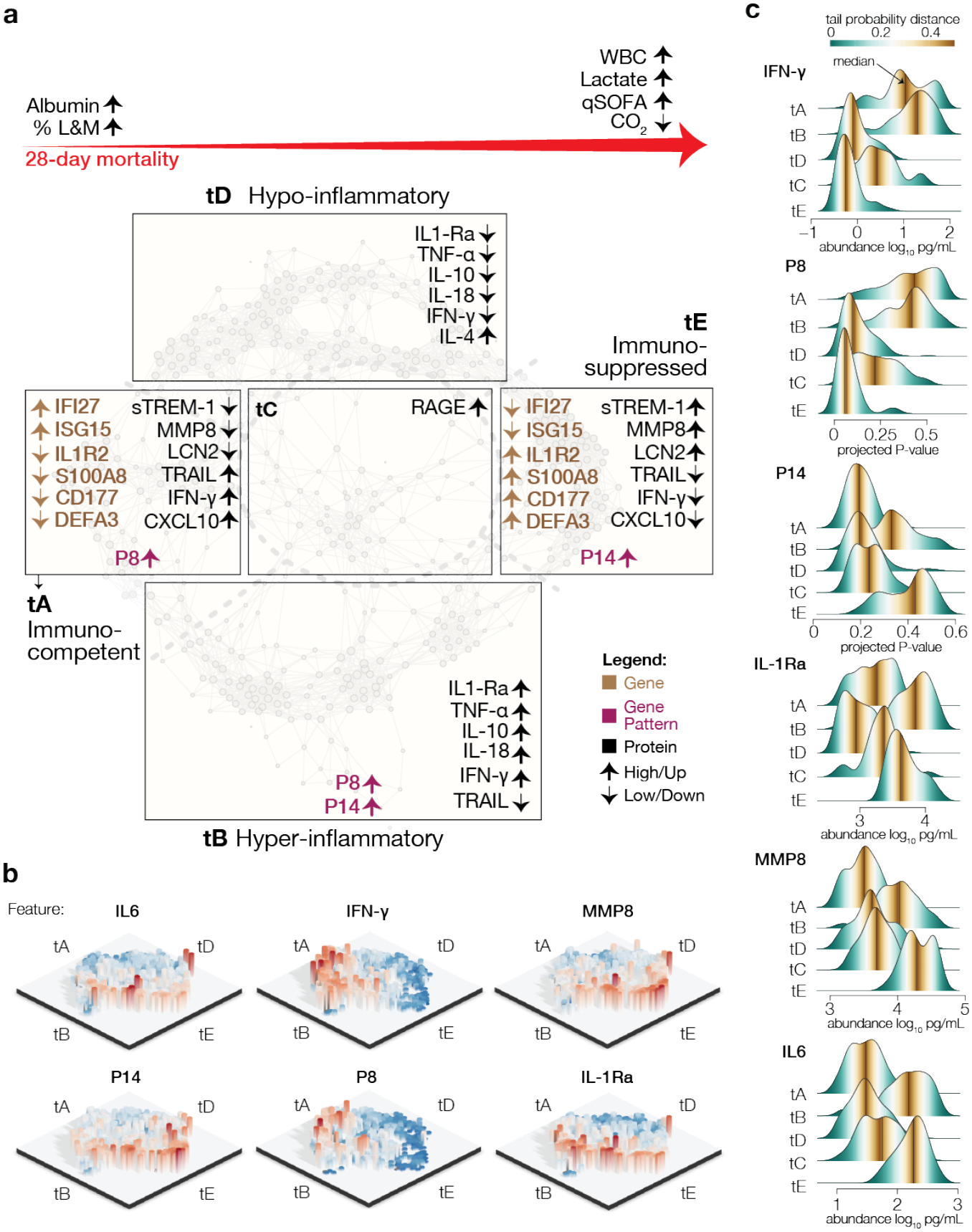
Soluble proteins map the host-response landscape in sepsis. (a) Final model highlighting important genes, gene patterns, and proteins distinguishing each proteomic TDA group. (b) Three-dimensional (3D) representation of the protein TDA network colored by the selected feature signal intensity. This was average protein abundance (log10 pg/mL) for proteins and average projected pattern P-value for CoGAPS patterns. (c) Density plots comparing the nodes feature intensities between TDA groups. Before plotting bottom and top 5th %-tile and 95th %-tile outliers were removed. The density ridge color fill reflects tail probability distance described in methods. Black horizontal line corresponds to median of the data.

The TDA-based stratification approach used here offers specific advantages versus other unstructured multidimensional scaling or discrete clustering techniques. Notably it is robust to noise and time which is a critical consideration for studies that integrate data from observational studies of critical illness across three continents where subjects are enrolled at different stages of illness [25]. The TDA soft clustering decomposition approach has been used to map trajectories through disease space and is well suited to datasets with structural complexity where subgroups may share overlapping features [24, 42]. Groups of subjects are represented as nodes in the graphical networks and the nodes with common subjects are connected through edges (Fig. S2a). The TDA analysis reported here identifies shared sepsis subjects at the boundaries of the proteomic subgroups that traverse the major mortality axis between immunocompetence (tA) and immunosuppression (tE) (Fig. 6b and c). Notably the subjects in nodes that span the boundary of the respective hyperinflammatory and immunosuppressed groups tB and tE share elevated levels of IL-6 and sTREM-1. Assessment of CoGAPS gene expression patterns that define cell types also reveals a similar duality where the immunosuppressive monocyte MS1 cell population is shared across both of these subgroups. In contrast these two groups markedly diverge with respect to levels of CXCL10 and IFN-γ suggesting a biological switch towards immune exhaustion in group tE (Fig. 6b and c). In contrast there are no directly shared subjects or edges between the orthogonal axis defined by the hypo- and hyperinflammatory tD and tB subgroups. This result suggests that both continuous and discrete underlying pathobiology is captured in this analysis.

Comparison of our results to proteomics studies of critical illness and sepsis cohorts in both HICs and LIMCs reveal common biological signatures that are shared by the TDA subgroups reported here. Three sepsis plasma proteome-based clusters (SPC1/2/3) were identified by consensus clustering of mass spectrometry data generated from the United Kingdom GAinS study cohorts [43]. SPC1 identifies the most severely ill patients and is characterized by elevated proteins and biological pathways versus SPC2 and SPC3 including IL-6, immune cell processes and extracellular matrix organization. Unsupervised clustering applied to data generated from cohorts in Uganda using a proximity extension assay identified the Uganda Sepsis Signatures One and Two (USS-1 and USS-2) [10]. USS-2 correlates with previously reported hyperinflammatory phenotypes and is distinguished by increased severity, an activated pro-inflammatory innate immune response, and T-Cell co-stimulation and exhaustion. Increased proteins in USS-2 include IL-6, IL-18, IL-10 and TNF-α most similar to the hyperinflammatory group tB from our global cohort (Fig. 2c). Another recent proteomics study that quantified 35 soluble proteins from patients with community acquired pneumonia across care settings reported three categorical dysregulated immune profile (DIP) stages with increasing syndrome severity and mortality [44]. This study also developed an ordered continuous DIP (cDIP) score across the cDIP1 to cDIP3 stages that incorporates sTREM-1, IL-6 and Procalcitonin to quantify dysregulation and predict response to immunomodulation. This continuous property is somewhat reflective of the major mortality axis in our TDA network across groups tA, tB and tE where sTREM-1, IL-6 and the MS1 gene signature increase. In contrast, the TDA analysis of the proteomics data from our global sepsis cohort revealed a molecular tipping point between tB and tE where CXCL10 and IFN-γ levels are divergent.

A move towards more informative subtyping with actionable mechanism or known biological drivers is proposed to take advantage of an endotyping strategy for sepsis [45, 46]. Recent results from the prospective ImmunoSep randomized control trial support the precision medicine paradigm shift to achieve improved sepsis outcomes that is embraced by oncology. A serum ferritin concentration threshold greater than 4420ng/mL was incorporated into ImmunoSep to direct intervention with the interleukin-1 receptor antagonist (IL-1Ra) anakinra [20, 47, 48]. Although four percent of the subjects in our cohort have ferritin levels above 4420ng/mL, none of the TDA subgroups in our study have median values above this threshold (Supplemental Data). IL-1Ra itself is however one of the most important analytes for subgroup specification between the hyper- and hypoinflammatory axis (Fig.6, Fig. S7a). ImmunoSep also incorporated measures of human leukocyte antigen DR (HLA-DR) molecules on circulating monocytes to classify subjects with immunoparalysis to guide treatment with recombinant human IFN-γ. Although we did not assess HLA-DR in this study we do note that the high mortality proteomic and transcriptomic subgroups tE and t1 are characterized by reduced interferon levels and are enriched for molecular signatures of immature myeloid cells (Fig 6a and b, Fig S7a). Recombinant human IL-7 (rhIL-7) has also shown promise for immunosuppressed sepsis subjects. The IRIS-7 clinical trial evaluated glycosylated rhIL-7 (CYT-107) for the treatment of sepsis-induced lymphopenia and found that administration of intramuscular IL-7 reversed severe lymphopenia and was associated with an increase in organ support free days [49, 50]. *Ex vivo* stimulation of whole blood from sepsis subjects using rhIL-7 similarly resulted in increased lymphocyte function and IFN-γ production suggesting that subjects that are assigned to the immunosuppressed subgroup tE reported here might benefit from this immunomodulator [51]. In other studies a prognostic enrichment threshold of 1050 pg/mL was identified for response to the TREM-1 inhibitor nangibotide [21]. Median levels of sTREM-1 in both non-survivors and survivors in high-mortality group tE (1616 and 1161pg/mL respectively) are above the 1050 pg/mL cutoff identified for prognostic enrichment of the nangibotide responder population (Supplementary Data) [21, 22]. The only other group identified above this threshold in our TDA stratification are the non-survivors in tB (1440 pg/mL). It is unknown if subjects in groups tB and tE would respond similar to inhibition of the TREM-1 pathway due to the divergent underlying biology of these two subgroups. Classifying endotypes with distinct targets or treatable traits that are clinically relevant is a critical step towards personalized medicine and the move away from the “one-size-fits-all” approach to critical illness.

Protein biomarkers from easily accessible biofluids, like plasma or urine, that provide clinical actionable information on disease diagnosis, severity, and response to treatment are of particular interest due to their translational potential. Our team has recently shown the potential of protein biomarkers to be deployed on point-of-care electrochemical or immunoassay sensors [52, 53]. Proteomic feature selection and prognostic modeling using the full global cohort analyzed in this study yielded a nine-protein logistic regression model with an AUROC of 0.801 for 28-day mortality prediction, comparable to an eight-transcript gene expression classifier reported previously for the same cohort (AUROC 0.810) and superior to the qSOFA clinical scoring tool (AUROC 0.72). These results support the translational value of targeted protein measurement for sepsis prognostication.

Importantly, stratified modeling within TDA subgroups improved performance in the subgroups with the highest clinical relevance. Within-group AUROC increased to 0.923 in the hyperinflammatory tB group and 0.825 in the immunosuppressed tE group, both exceeding the overall model (Fig. 3a). This pattern is consistent with the hypothesis that analyte-mortality relationships are partially obscured by biological heterogeneity at the cohort level, and that endotype-aware modeling can unmask prognostic signals that are diluted in aggregate analyses. The practical implication is that proteomics-based endotyping may add value not only for biological classification but also for refining mortality risk estimation within enriched patient populations. In summary the results reported here have direct translational potential and provide a biologically grounded basis for therapeutic enrichment strategies and biomarker-based solutions for sepsis in both HICs and LIMICs.

## CONCLUSION

Plasma proteomic profiling of a geographically diverse global sepsis cohort using TDA identified five immunologically coherent endotypes that converge with host gene expression defined subgroups across major axes of immune dysregulation and mortality. The proteomic stratification suggests patient subsets with distinct therapeutic relevance, including populations enriched for sTREM-1-targeted therapy and immunosuppressed patients who may benefit from immunomodulator-based immune restoration. Simplified protein classifiers based on the major biological structure and prognostic features of the network and could be translated and deployed on point-of-care platforms, offering a feasible path to precision endotyping and prognostication in both HIC and LMIC settings. Taken together, these findings support the convergence of multi-omic endotyping toward common biological states in sepsis and provide a foundation for biomarker-guided clinical trial design that reflects the full immunological diversity of the global sepsis burden.

## METHODS

### Study cohort

Subjects were enrolled as part of an international observational sepsis study [54] at clinical sites in Cambodia (n=198), Ghana (n=183) and the United States (n=180). A detailed description of the study cohort and its clinical characteristics was provided by [16]. Briefly, adult subjects (≥18 years) were hospitalized with a suspected active infection, and were required to meet at least two of the clinical criteria for Systemic Inflammatory Response Syndrome (SIRS): hyperthermia >38.3°C or hypothermia <36°C; tachycardia >90 bpm; tachypnea >20 bpm; leukocytosis (>12,000 μL^-1^) or leukopenia (<4,000 μL^-1^); hyperglycemia (6.7mmol/L) in the absence of diabetes; and/or an acutely altered mental status [55]. In-depth information on the patients’ demographics, socio-economic status, medical history, current medication and recent pathogen exposure history were collected at enrollment. Patient health status was monitored throughout the hospital stay and at discharge, and included physical examination and monitoring of symptoms and vital signs. Follow-up visits were scheduled for 28 days, 6 months and 12 months after enrollment to record long-term disease outcomes and patient health status. A primary outcome for this study was sepsis-related mortality, which was defined as non-survival due to sepsis at the time of each follow-up visit (e.g., 28-day mortality).

### Consent to Participate and Ethics Statement

All study protocols were approved by the Naval Medical Research Command (NMRC) Institutional Review Board (IRB) (Cambodia sepsis study #NMRC.2013.0019; Ghana sepsis study #NMRC.2016.0004-GHA; US sepsis study (Duke #PRO00054849) in compliance with all applicable Federal regulations governing the protection of human subjects as well as host country IRBs. The study protocol in Cambodia was approved by the Cambodian National Ethics Committee for Health Research (NECHR). The protocol in Ghana was approved by the Committee on Human Research, Publication, and Ethics (CHRPE) at Kwame Nkrumah University of Science & Technology. All procedures were in accordance with the ethical standards of the Helsinki Declaration of the World Medical Association. All patients, or their legally authorized representatives, provided written informed consent. Compensation was only provided to cover transportation costs for follow-up visits.

### Protein analysis

Selected protein quantification was done using peripheral blood platelet-poor plasma processed from EDTA vacutainers on either the Protein Simple Ella or Luminex immunoassay system (both R&D Systems, Minneapolis, MN, USA), according to the manufacturers’ specifications. The Ella assay targeted the following analytes: Angiopoietin-2 (ANG-2), B7 homolog 1 (B7-H1), C-X-C motif Chemokine Ligand 10 (CXCL10), D-dimer, E-selectin, Ferritin, Granulocyte-Macrophage Colony-Stimulating Factor (GM-CSF), Intercellular Adhesion Molecule 1 (ICAM-1), Interferon gamma (IFN-γ), Interleukin-1 beta (IL-1β), Interleukin-1 Receptor Antagonist (IL-1Ra), Interleukin-4 (IL-4), Interleukin-5 (IL-5), Interleukin-6 (IL-6), Interleukin-10 (IL-10), Interleukin-12p70 (IL-12p70), Interleukin-17A (IL-17A), Interleukin-18 (IL-18), Lipocalin2 (LCN2), Receptor for Advanced Glycation Endproducts (RAGE), TEK tyrosine kinase (TIE-2), Tumor Necrosis Factor alpha (TNF-α), Tumor Necrosis Factor Receptor 1 (TNF-R1), TNF-Related Apoptosis-Inducing Ligand (TRAIL), TNF-inducible gene 14 protein (TSG-14) and Vascular Endothelial Growth Factor A (VEGF-A). In addition, Matrix Metalloproteinase-8 (MMP-8) and von Willebrand Factor A2 (vWF-A2) were measured on the Luminex system (R&D Systems, Minneapolis, MN, USA). Protein concentrations were calculated using external standard curves generated for each analyte and are reported in pg/mL. Although sample selection for analysis was randomized, it should be noted that three separate shipment lots of Ella cartridges were used.

### Proteomic data curation and batch normalization

Protein measurements below the lower limit of quantification (LLoQ) were imputed using the lowest reliably recorded value for the specific protein across all samples measured using that set of cartridges. The same approach was used for measurements above the upper limit of quantification (ULoQ), for which the highest reliably recorded values were used. A small number of missing values were imputed using *k*-nearest neighbor imputation using *scikit-learn* package in Python (sklearn.impute.KNNimputer; using k=4) [56].

A comparison of protein concentration distributions measured on the Ella system indicated significant differences between the three-assay cartridge lots. Therefore, all Ella-measured protein concentrations were normalized across these three analytical batches using a parametric, empirical Bayesian adjustment [57], using the 28-day mortality outcome as a covariate. This normalization was performed in *R* (version 4.2.2) using the *ComBat* function of the Bioconductor *sva* package (version 3.15) [58]. No analytical batch normalization was required for the proteins measured by Luminex assay.

### Topological Data Analysis

Topological data analysis (TDA) was used as an unbiased method for clustering sepsis patients with similar protein profiles and identifying trends within the study cohort. TDA was performed using the Mapper algorithm (Sing et al., 2007), implemented on the web-based Eureka AI machine intelligence platform (SymphonyAI, Palo Alto, CA, USA). Protein concentrations were clustered using a normalized Pearson correlation similarity matrix and a proprietary “Neighborhood” lens function, which generates an embedding of high-dimensional information into two dimensions with a *k*-nearest neighbor graph of the original data. TDA networks were generated for a range of resolution settings to determine the persistence of node clusters and their interrelatedness, as described by [59]. This information was used to delineate a final set of interconnected clusters within the TDA network of patients with similar protein concentration profiles.

### Statistical Analysis and Modeling

The patient list was filtered to the 522 patients with 28-day mortality information before being compared on site, sex, and age in the R statistical environment. In comparison of subjects across different data modalities data was filtered to 465 patients, all of which had information on proteins and transcripts available. Continuous variables were compared using Welch’s two-sample t-test, while discrete variables used Chi-Squared test.

Feature selection was performed on the proteomics data with the outcome of 28-day mortality. Recursive Feature Elimination (RFE) selecting for 10 features, followed by Exhaustive Feature Selection (EFS) with stratified k-fold cross-validation, was applied to all patients with known 28-day mortality outcomes to define the best performing feature set. The performance of each individual protein included in the EFS was determined, followed by the performance of all possible combinations of two proteins. This process was continued for all possible combinations of up to ten proteins (the maximum number of proteins selected by RFE). Methods were completed using both random forest and logistic regression classifiers to compare performance, measured by area under the ROC curve (AUROC). Similarly, feature selection was also performed on the proteomics data with the outcome of 28-day mortality within each TDA group using RFE and EFS as previously described with a random forest classifier. To characterize the most important proteins for placement in each TDA group, feature selection was also performed using TDA group (one versus rest) as an outcome.

All modeling as well as plotting of ROC curves were performed in Python (v3.9.12). The *LogisticRegression*, *RandomForestClassifier*, *RepeatedStratifiedKFold*, *roc_auc_score*, and RFE functions from the sklearn (v1.4.1, as well as the ExhaustiveFeatureSelector function from the *mlxtend* (v0.23.0), were used to perform modeling. The stratified k-folds were run with 5 repeats and 5 splits. The cross-validation score used AUROC as a scoring metric. The mean and standard deviation of the resulting AUROCs were calculated using mean and std functions from *sklearn* (v1.4.1). ROC curves were plotted with the *matplotlib* package (v3.8.3) and the RocCurveDisplay function from *sklearn* (v1.4.1).

### Clinical Comparative Analysis

All clinical comparative analysis was conducted in the R statistical environment. For all the analysis, data was filtered to only retain those continuous and discrete clinical variables that (i) had data from all three site, and (ii) data was available for members in all five TDA groups across all 522 subjects. There were 17 continuous clinical and 13 discrete variables with at least one statistical significance between TDA groups. To describe the relative differences between TDA groups continuous data was normalized by calculating z-score where: z-score = [mean value - group mean] / group standard deviation. To compare relative differences between TDA groups discrete data was converted to percentage values per TDA group. Statistical comparisons were performed using Welch’s t-test for continuous variables and Chi-square or Fisher’s exact test.

### Transcriptomic analysis

RNA-Sequencing data corresponding to the patients considered in this study has been previously reported and deposited in dbGaP (accession phs003661.v1) [8]. Briefly, the raw fastq data was quality-filtered using *Fastp* software [60]. Passing reads were aligned to human genome (Gencode - GRCh.38.p13) using *Hisat2* software [61], and gene abundance quantitated using *Stringtie* software supplied with primary assembly gene annotation (Gencode, version 41) [62, 63]. The raw count data and normalized transcripts per million data (TPM) were then used in across different analyses.

### Differential Gene Expression (DGE) and Gene Set Enrichment Analysis (GSEA)

Raw count data that was previously described in Chenoweth and Brandsma et.al., (2024) was loaded into R and analyzed using *DESeq2 (v1.50.2)* statistical package [64]. Sex was included as a covariate across all the comparative experiments within the design variable (∼tdaGroup + sex). The results were filtered to only retain protein coding genes that were statistically significantly different in each comparison (p-value ≤ 0.05). GSEA analysis was performed using *clusterProfiler (v4.18.4)* and its *GSEA* function in conjunction with Hallmark dataset from Molecular Signatures Database (MSigDb) [65, 66]. The results were plotted as a heatmap or stacked barplot using *ggplot* package [67].

### Sepsis Response Signatures (SRS) analysis

To classify the patients considered in this study into the SRS groups we used the *SepstratifieR* R package [39] and transcriptomic data described previously by Chenoweth et.al [8]. The subject cohort was filtered to only include subjects that are present in proteomic TDA analysis, had transcriptomic data, and have 28-day mortality information. The final group included 465 subjects. The SepstratifieR was then ran on the same set of subjects split into either gene-based TDA groups or protein-based TDA groups. The overlap of subjects was plotted using *ggplot2* and *ggsankey* [68]. To summarize the probability of being in any given SRS group, assignments were plotted as violin plots with a mean SRS-group membership probability below the plot.

### Transfer learning using CoGAPS Data

To relate immune-phenotyping patterns described previously [9] to the protein and gene networks we obtained published the pattern A values, used the TPM values described in above methods sections, and used *ProjectR* package [34]. First, the TPM values were log2 normalized and then used to calculate average gene expression per node of either protein or gene TDA network. Next, the gene-level A values were projected into the nodes table, and the ranked projection values used as a fill color for the respective network graph. The raw projection values were also plotted as boxplots per TDA group and used to generate density plots.

### Density plots

The average protein abundance (in log10 pg/mL) or projected CoGAPS pattern value was calculated for each node of the protein network node members. Next, the values that fell below 0.05 and above 0.95 quantile (considered to be outliers) for each TDA group were removed. The data for each TDA group was plotted as density ridges using *stat_density_ridges* function from *ggridges (v0.5.7)* package with scale set at 3 [69]. The tail probability distance used for color fill was calculated as follows: 0.5 – abs(0.5 – stat(ecdf)), where ‘ecdf’ stands for empirical cumulative distribution function within the *ggplot2* package [67]. A horizontal line at 0.5 quantile was shown and marked as median.

### Data Availability Statement

Relevant data has been provided in a Supplementary Information. RNA sequencing data has been described previously in Chenoweth, Brandsma et al. 2024. Gene expression pattern values have been previously described in Chenoweth, Colantuoni et al. 2024.

## Acknowledgements

We thank the efforts of those in the Austere environments Consortium for Enhanced Sepsis Outcomes (ACESO) and the Accelerating Translational Research Solutions in Severe Infection (ATLAS) programs. We also acknowledge the participation of the clinical and research teams at Komfo Anokye Teaching Hospital, Takeo Provincial Hospital and Duke University Hospital. The views expressed here are those of the authors and do not necessarily reflect the official policy or position of the Defense Health Agency, Department of War, nor the U.S. Government. The views expressed herein are those of the authors and do not reflect the official policy or position of the Henry M. Jackson Foundation for the Advancement of Military Medicine Inc. (HJF). References to non-federal entities or their products do not constitute or imply Department of Defense endorsement of any company, product or organization.

## Author Contributions

J.G.C., J.B., D.A.S., P.G., E.C., S.K., D.V.C., and K.L.S. conceived the study. Gene expression analysis, bioinformatics, feature selection and prognostic modeling were performed by P.G., E.C., J.B., and D.A.S. Data interpretation was performed by J.G.C., P.G., E. C., J.B., D.A.S., S.K., D.V.C., F.B.A. and K.L.S. Clinical interpretation and human subjects research were supported by T.V. and G.O. Sample testing was performed by M.G.B., M.D., W.H., W.R.H. and K.L.S. The manuscript was written by E.C., J.G.C., P.G., and D.A.S. with input from all authors.

## Supplementary Information for

**Figure S1:**
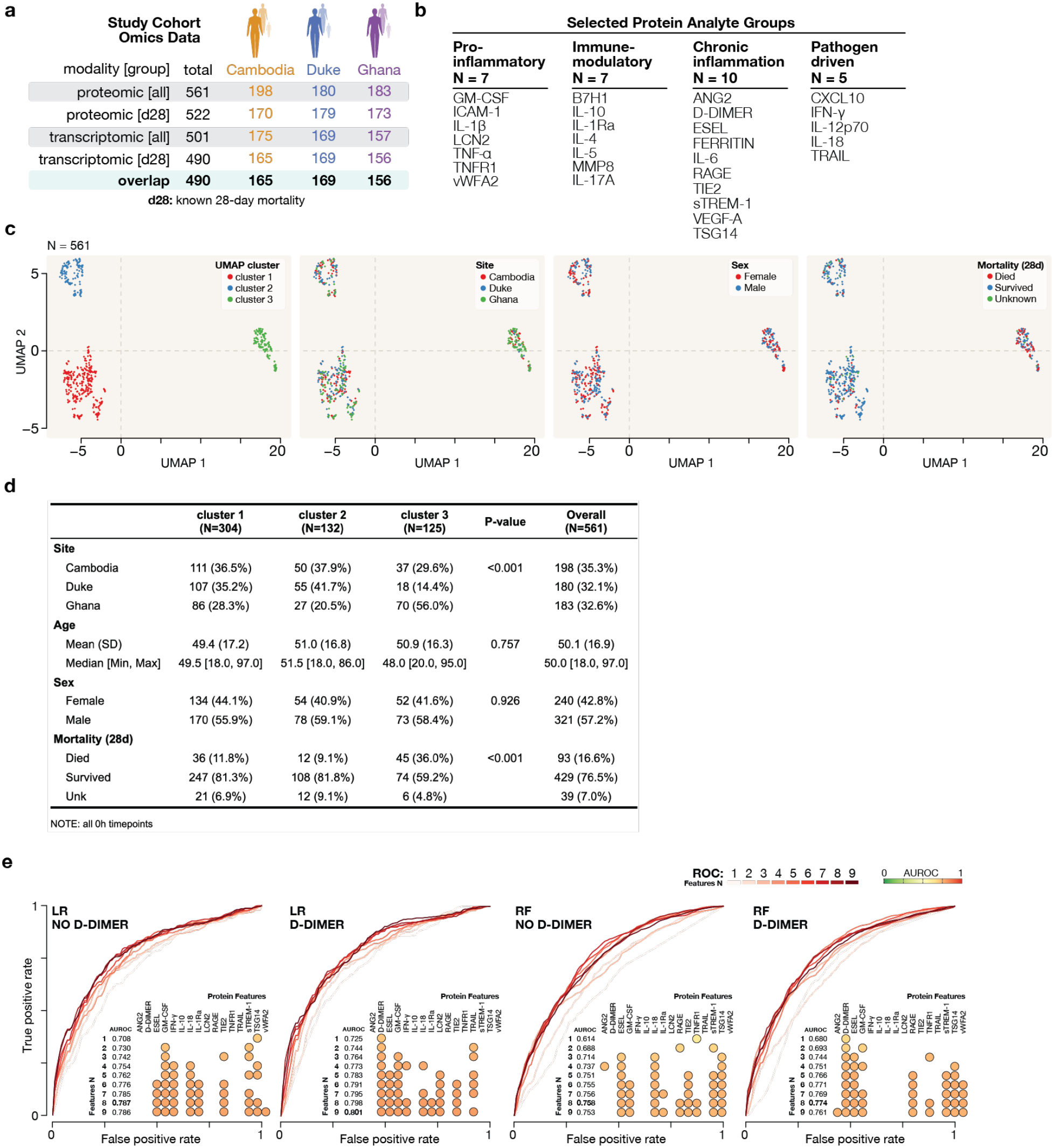
Prognostic modeling using proteins measured in a combined cohort of sepsis subjects. (a) Table summarizing the data sets used in this study. A total of 561 subjects had protein measurement data of which 522 subjects had information on 28-day mortality available. A previously published study of the same cohort had transcriptomic information for 501 overlapping subjects of which 490 subjects had information on 28-day mortality (Chenoweth and Brandsma et.al., 2024). The numbers of subjects from each site are listed. (b) Table showing the 29 protein analytes selected for analysis grouped on immune function based upon expert review. (c) Uniformed manifold approximation and Projection (UMAP) analysis of the protein abundance measurement for 561 subjects in the cohort identifies three patient clusters. (d) Summary statistics comparing site, age, sex, and 28-day mortality in the UMAP clusters shown in (c). Age and sex do not differ between the three clusters, however there are significant differences in site distribution and 28-day mortality along UMAP 1 component. Statistical comparison of numeric variables was performed using Student’s two sample t-test, analysis of variance for more than two variables, and categorical variables were evaluated with Pearson’s Chi-squared test. (e) The area under receiver operating characteristic (AUROC) curves using either a logistic regression (LR) or random forest (RF) classifier with and without D-DIMER using the entire cohort data. Regardless of the model, the maximal performance is achieved with 8 or 9 protein features. The combination of features and AUROC values are show in the inset of each plot.

**Figure S2:**
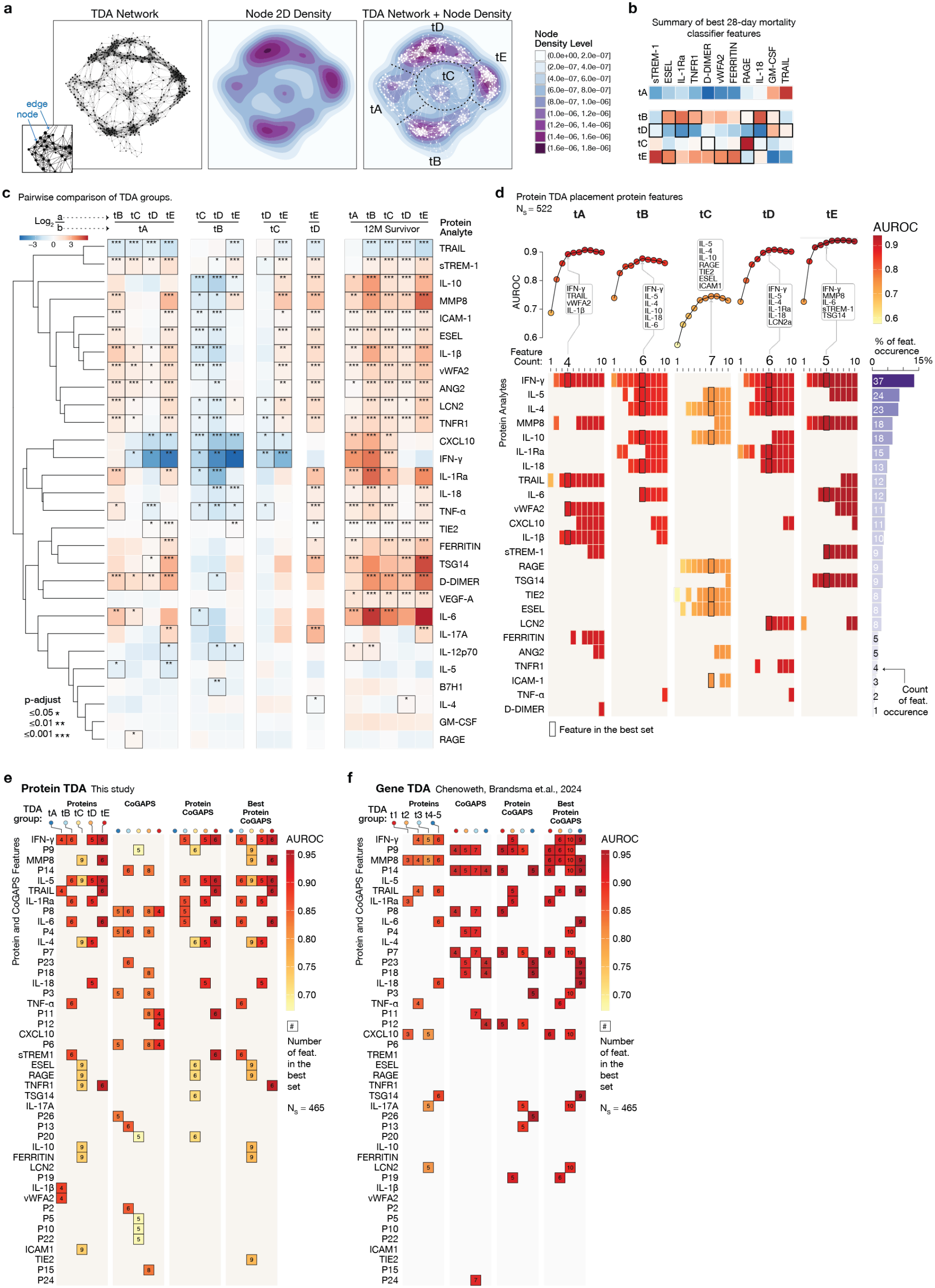
Variation in protein signatures across TDA subgroups. (a) Density plot overlayed onto the protein TDA network depicting aggregation of individual nodes in five distinct high-density regions in accordance with the defined TDA groups. (b) Cropped heatmap showing all the protein TDA features identified in feature modeling (Fig. 3a). (c) Heatmap showing log2 fold change comparing median protein abundance between pairs of TDA groups and 12M survivors. The stars summarize statistical significance. The statistical comparison was performed using Student’s two sample t-test. The strength of significance where adjusted p-value ≤ 0.05 = *, ≤ 0.01 = **, ≤ 0.001 = ***, no significance = no symbol in the box. (d) Plot describing feature selection of proteins relevant to placement of the 522 subjects into protein TDA network subgroups. Top plot shows AUROC improvement with increasing number of features. The most optimal feature set for each subgroup is indicated in the box. Heatmap on the bottom describes interaction of all proteins as features for the different TDA groups. Barplot on right summarizes percentage of times the indicated protein was a relevant feature in a feature selection set. (e) Heatmap describing feature selection for 465 subjects that had protein and CoGAPS data. Panels show performance of best performing feature set for each TDA group in single modality versus combined modality approaches. Full data set is shown in Supplementary Data. (f) Same analysis as in e) but for placement into gene TDA network described in Chenoweth, Brandsma et. al., 2024.

**Figure S3:**
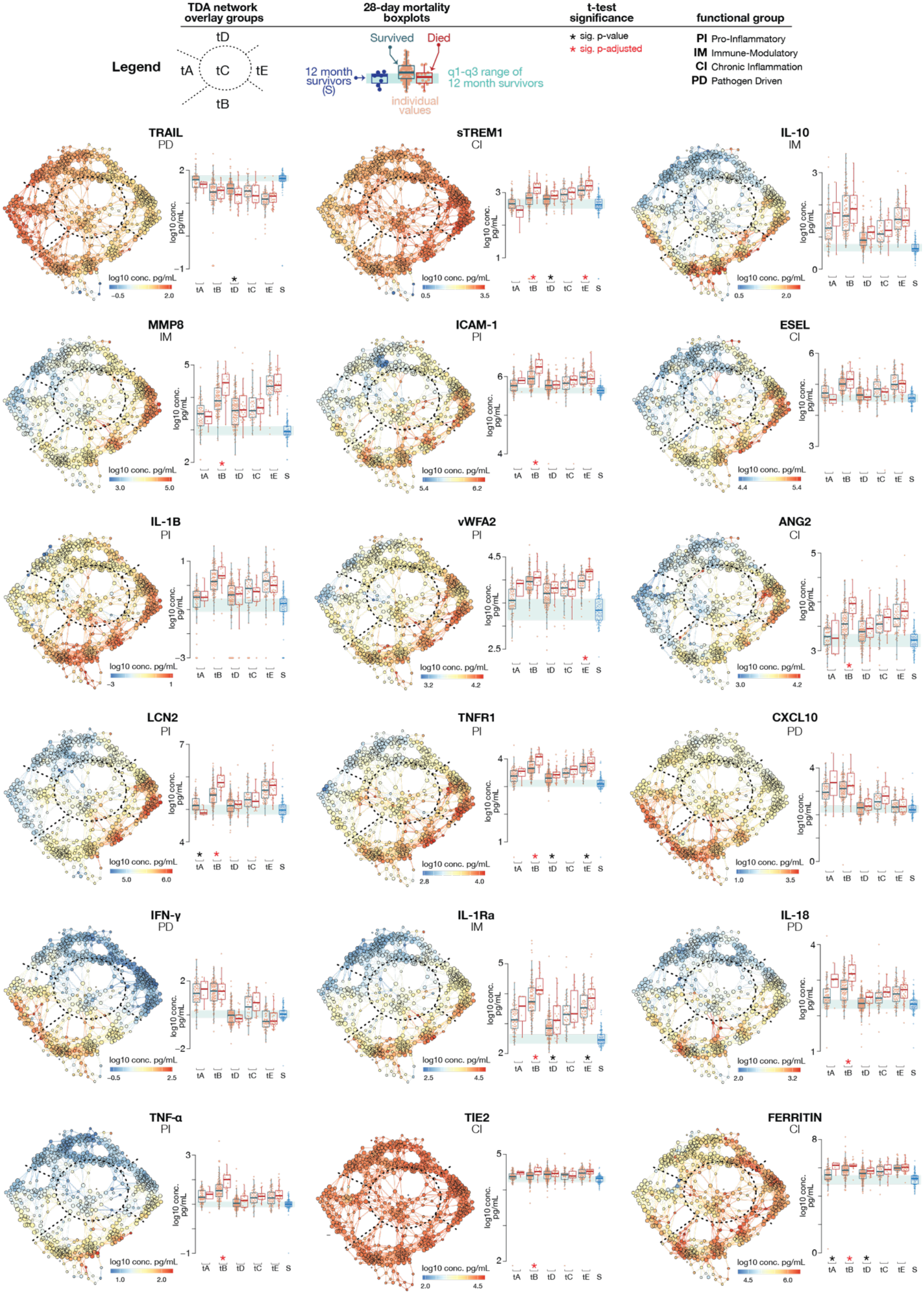
Abundance of 18 of 29 proteins across the TDA network. TDA network with nodes colored by mean protein abundance measurements. The black dashed line depicts approximate boundaries identifying five distinct patient sub-groups. The boxplots show comparison of protein abundance between each TDA group and between subjects 28-day survival (died = red boxplots; survived = cyan boxplots). The thick horizontal line corresponds to median; the box describes interquartile range; whiskers show min and max values. The blue shaded area corresponds to interquartile range for subjects that survived to 12 months post enrollment (S, blue boxplot and data points). All values are plotted as points for clarity. Student’s two sample t-test was used to evaluate significance between subjects based on 28-day mortality. The difference is annotated by a black star (p-value ≤ 0.05) and red star (adjusted p-value ≤ 0.05). The functional group is show using a two letter code below the name of each analyte and includes the following protein groups: PI = pro-inflammatory, IM = immune-modulatory, CI = chronic inflammation, PD = pathogen driven.

**Figure S4:**
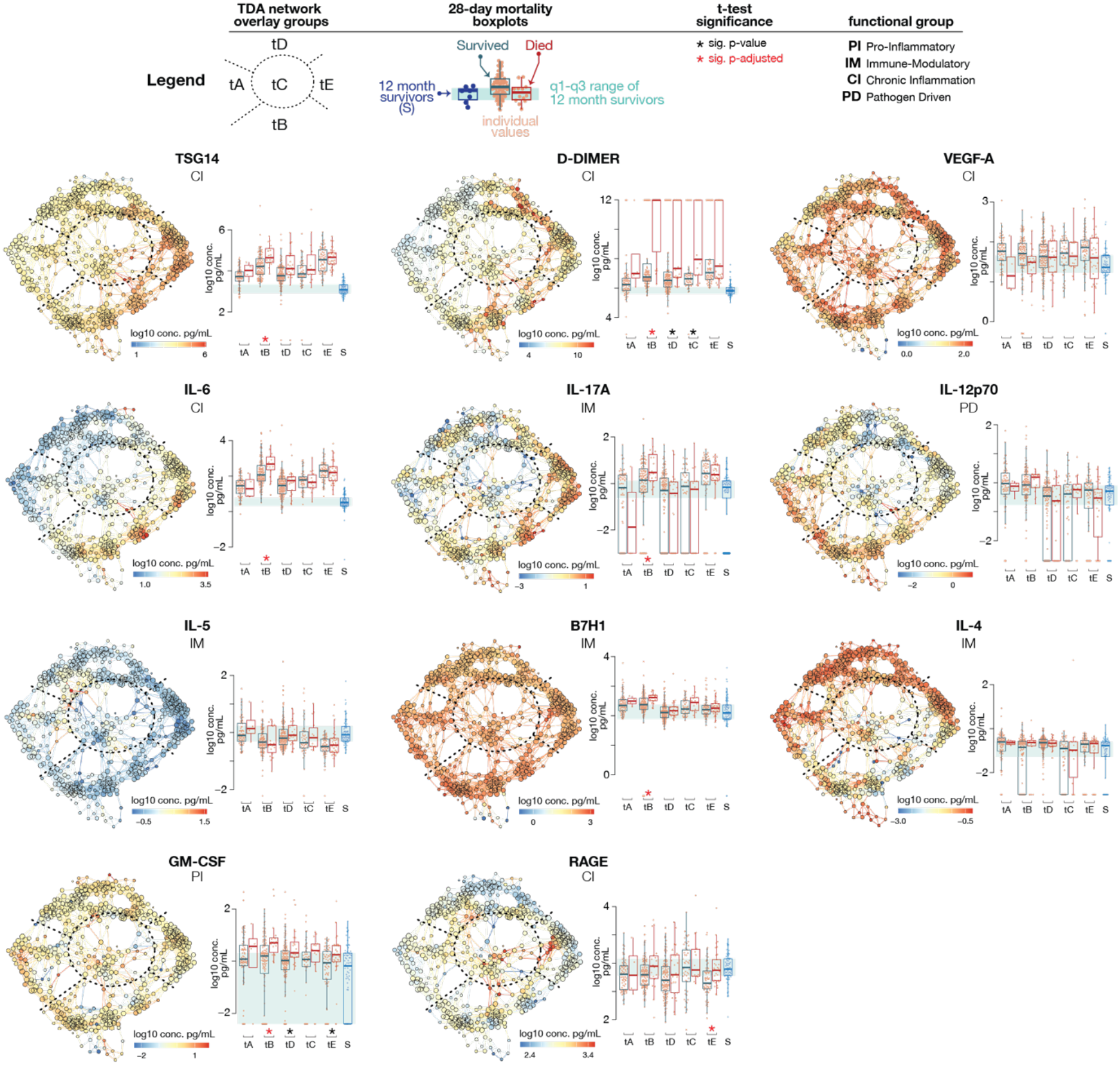
Abundance of 11 of 29 proteins across the TDA network. TDA network with nodes colored by mean protein abundance measurements. The black dashed line depicts approximate boundaries identifying five distinct patient sub-groups. The boxplots show comparison of protein abundance between each TDA group and between subjects 28-day survival (died = red boxplots; survived = cyan boxplots). The thick horizontal line corresponds to median; the box describes interquartile range; whiskers show min and max values. The blue shaded area corresponds to interquartile range for subjects that survived to 12 months post enrollment (S, blue boxplot and data points). All values are plotted as points for clarity. Student’s two sample t-test was used to evaluate significance between subjects based on 28-day mortality. The difference is annotated by a black star (p-value ≤ 0.05) and red star (adjusted p-value ≤ 0.05). The functional group is show using a two-letter code below the name of each analyte and includes the following protein groups: PI = pro-inflammatory, IM = immune-modulatory, CI = chronic inflammation, PD = pathogen driven.

**Figure S5:**
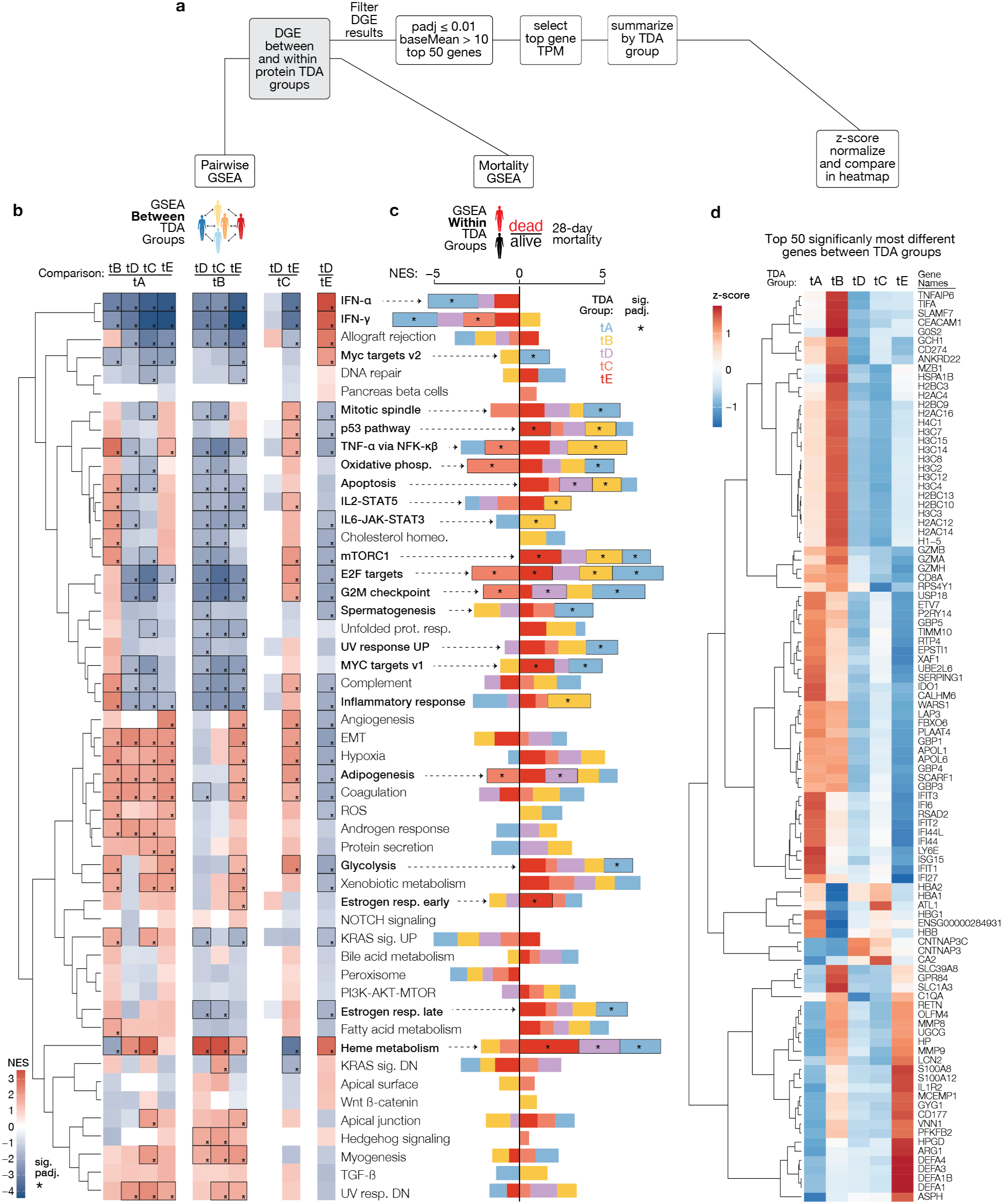
Gene-based comparison identifies biologically coherent subgroups and biomarkers. (a) The diagram summarizing the steps in performing gene-based comparison and analyses. Previously published gene data (Chenoweth, Brandsma, et al. 2024) was used to perform differential gene expression analysis (DGE). The results were then used in gene set enrichment analysis (GSEA) comparing subjects between the protein TDA groups and within the protein TDA groups using the 28-day mortality outcome. The top genes identified to be differentially expressed between protein TDA groups were then selected and analyzed. (b) Heatmap showing results of GSEA analysis comparing the protein TDA groups between each other. (c) The stacked barplot showing results of GSEA analysis comparing subjects that either survived or died by 28-days post enrollment in each TDA group. Strength of significance in (b) and (c) comparisons is marked by stars where adjusted p-value ≤ 0.05 = *, ≤ 0.01 = **, ≤ 0.001 = ***, no significance = no symbol. (d) Heatmap comparing mean expression of top differentially expressed genes between protein TDA groups. All the genes were identified as statistically different between TDA groups. The TPM expression values were z-score normalized across TDA groups for simpler comparison.

**Figure S6:**
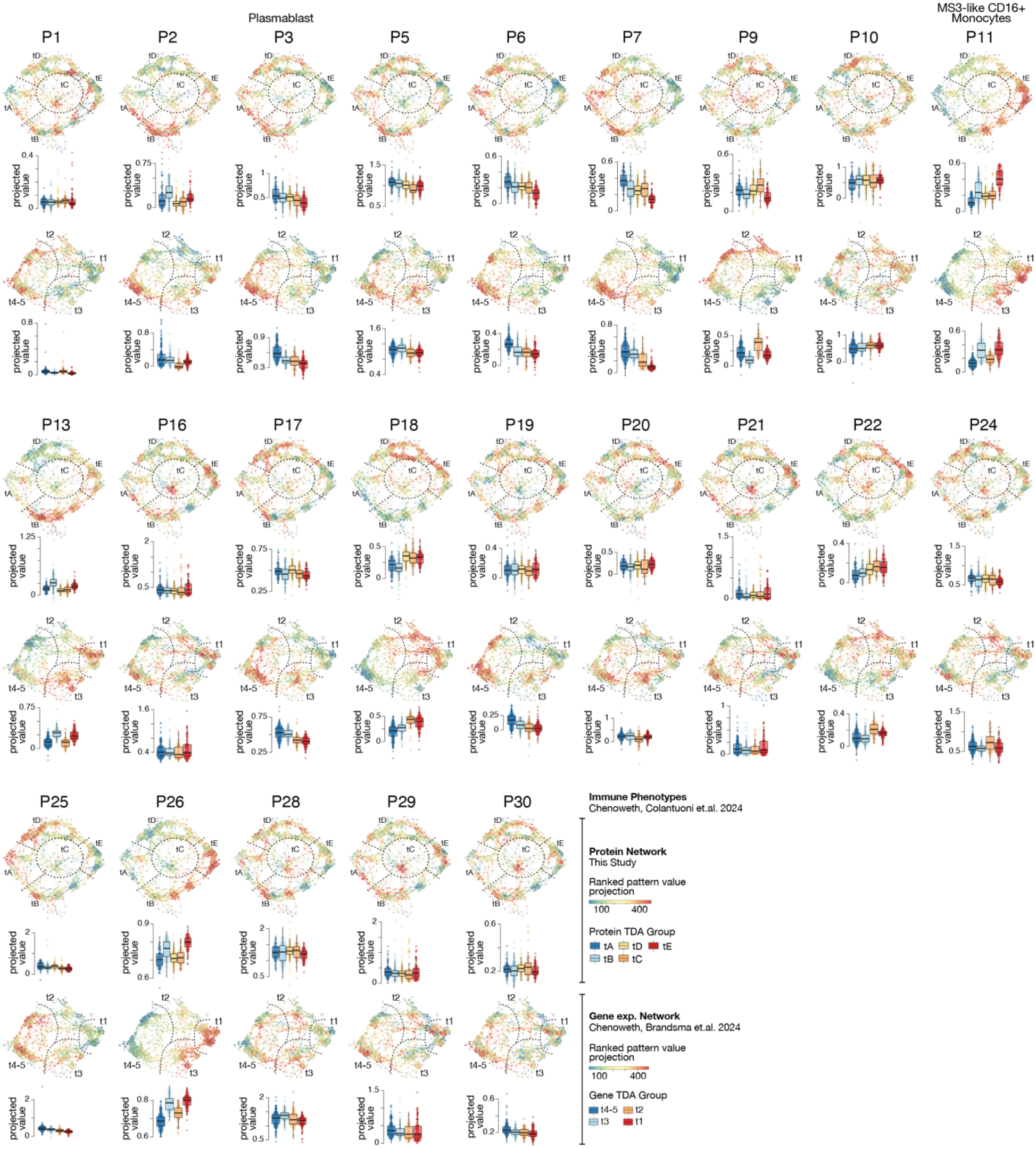
Protein TDA groups recapitulate transcript-based endotypes and longitudinal immune phenotypes. The longitudinal immune phenotype CoGAPS patterns described by Chenoweth and Colantuoni et. al., (2024) were projected into the gene and protein TDA networks. The networks were plotted side-by-side and colored by ranked projection values for ease of comparison. The raw projection values for each TDA plot and group were plotted as boxplots below. The thick horizontal line corresponds to median; the box describes interquartile range; whiskers show min and max values.. All values are plotted as points for clarity.

**Figure S7:**
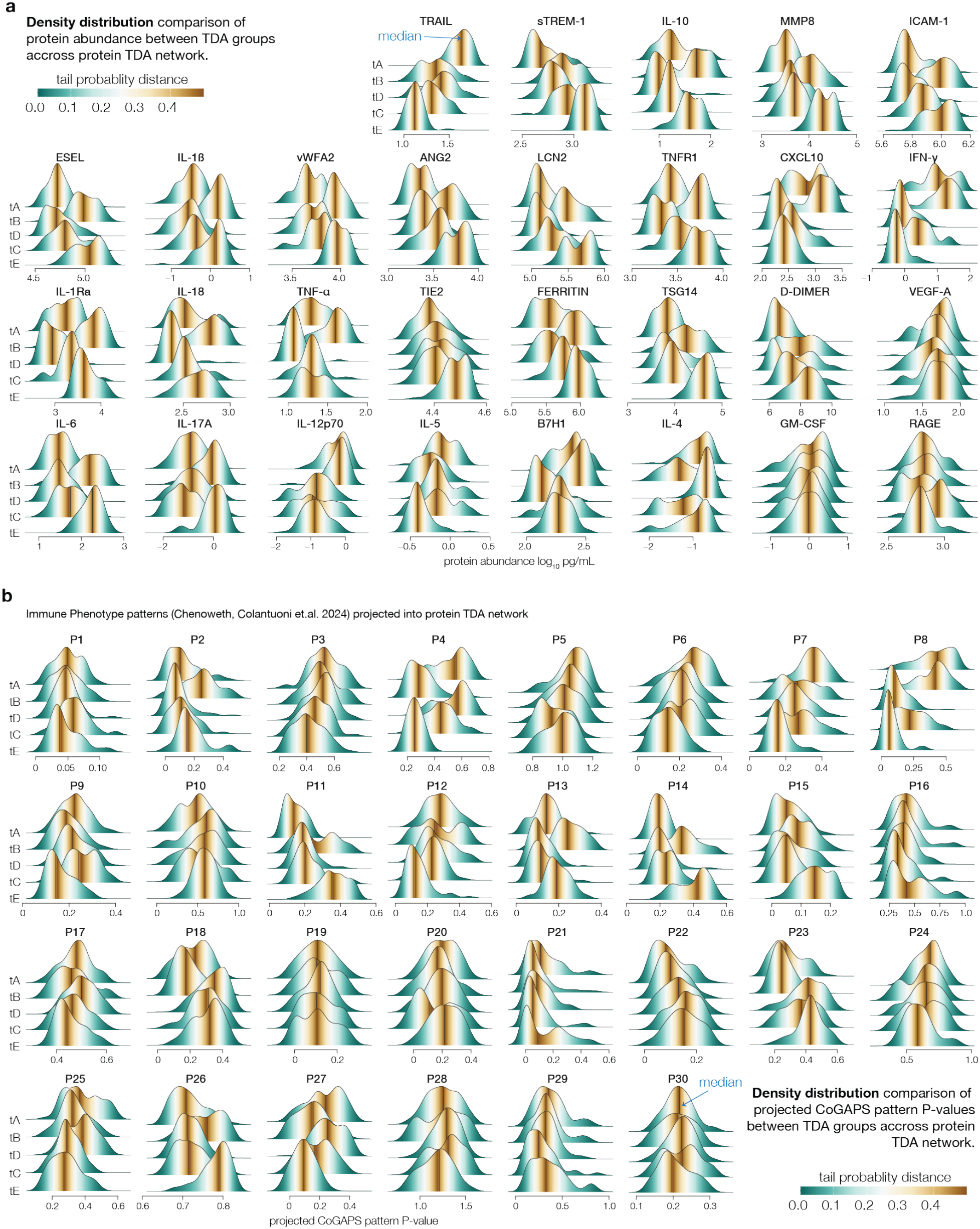
Protein and CoGAPS pattern features distinguish protein TDA groups. (a) Density plots comparing inner 90% of nodes in each TDA group within the protein network. The nodes were colored by tail probability distance described in the methods. X-axis of each plot is average protein abundance in log10 pg/mL units. The horizontal black line corresponds to median of the data. (b) Same as in a), but for average projected CoGAPS pattern values from Chenoweth, Colantuoni et.al, 2024 study.

